# Seed-to-seed variance in abscisic acid explains variation in germination within Arabidopsis seed lots

**DOI:** 10.64898/2026.12.11.773218

**Authors:** William Bezodis, Steven Penfield

## Abstract

During seed set, seeds develop primary dormancy characteristics that disperse progeny in space and time, lower competition between kin, and maximise the fitness of the mother plant. These bet-hedging strategies have an obvious developmental basis in many species, but in species with physiological dormancy, including *Arabidopsis* and many crops, how genetically identical seeds come to exhibit variation in germination characteristics is unclear. Here we show that seeds that share nearby placental connections to the mother plant have correlated germination outcomes. Furthermore, using the ABACUS2 abscisic acid (ABA) biosensor we reveal that during seed maturation variation in seed ABA levels is predictive of germination performance. However, understanding the source of this ABA variation was confounded by small and often insignificant differences in detected ABA levels between wild type and ABA-deficient genetic backgrounds by ABACUS2. We conclude that understanding the source of ABA content variation between seeds could enable improvements to seed lot uniformity.

**Highlight:** Here we measure ABA levels and germination performance in single seeds and reveal that noise in seed ABA content explains variation in germination performance after sowing.

## Introduction

Bet hedging is an evolutionary phenomenon through which organisms adapt to variable and heterogenous environments to maximize their fitness in space and time. In its simplest form, bet-hedging can be viewed as a sacrificing of mean fitness in any one environment to ‘produce a lineage that survives and reproduces over a wider range of environments than experienced by individual organisms’ (Slatkin, 1974; Starrfelt and Kokko, 2012). In this way, bet-hedging strategies adapt populations to the presence of fluctuating selection pressures (Simons, 2009). Seed dormancy is a classical example of bet-hedging in plants, through which parent plants optimize their progeny fitness by preventing germination in otherwise favourable environments (Bewley, 1997). At seed set diversity in dormancy strategies disperses germination of a seed lot in space and time. Heterogeneity in germination strategy reduces competition among siblings by distributing germination between current and new habitats, while controlling the proportion of the population that is actively growing versus the population of a soil seed bank (Starrfelt and Kokko, 2010; Springthorpe and Penfield, 2015, Bezodis and Penfield, 2024). The clearest examples of seed dormancy bet hedging come from the study of heteromorphism (Gianella et al., 2021). In heteromorphism, variation in fruit and seed morphology is coupled to variation in physiological dormancy, enabling co-optimisation of fruit and seed behaviour to deliver diversity in dispersal behaviour. In many species heteromorphism is environmentally driven, with variation in seed set conditions affecting fruit and seed morphology, dehiscence and seed coat properties, in addition to seed physiology (Maun and Payne, 1989; Arshad et al., 2019; Chandler et al., 2024). Further, in seeds dispersed within a dry pericarp the pericarp plays a key role in seed dormancy. Together, these observations reveal the importance of the mother plant in the establishment of bet-hedging strategies (Penfield, 2017).

Primary dormancy is defined as dormancy states established during seed set on the mother plant and is dependent on the seed response to the hormone abscisic acid (ABA) during seed development and maturation (Groot and Karssen, 1992). ABA accumulates in the zygote itself, but also in the fruit where ABA levels and ABA responses are also dependent on the environment during seed set (Benech-Arnold et al., 1991; Mohammed et al., 2019; Ignatz et al., 2019; Chandler et al., 2024; Chen et al., 2025). This suggests that ABA in the mother plant is important for establishing the morphological and physiological events in developing seeds that enable bet-hedging germination strategies. This view is further supported by studies of germinating seeds which showed that noise in seed ABA level or response to ABA is sufficient to cause bifurcating behaviour and can theoretically give rise to the observed germinating or non-germinating states in *Arabidopsis* seeds (Topham et al., 2017; Johnston and Bassel, 2018).

In *Arabidopsis*, ABA levels during seed maturation vary between individual seeds (Kanno et al., 2010) providing a potential source of noise that could account for variation in germination behaviour. However, it is currently unclear whether seed to seed variation in ABA levels is in itself sufficient to cause changes in germination performance because ABA content and germination frequency could not be measured in the same seeds. Here we use the ABACUS2-400n ABA biosensor (Rowe et al., 2023) to quantify ABA levels during seed maturation, using low temperatures to induce primary seed dormancy. We show that accumulation of ABA during early seed set and maturation is correlated with seed dormancy variation between seeds. However, during our study we revealed important limitations in the use of the ABA biosensor. Seed ABA read by the sensor did not show the position effect seen in germination or reliably reveal differences in ABA levels between WT and well-known ABA biosynthesis mutants. Later we discuss implications for the use of ABACUS2.

## Results

The establishment of primary seed dormancy during Arabidopsis seed set can be examined by dissection and sowing of seeds from around torpedo stage onwards (Matakiadis et al 2009; Chen et al., 2025). For this reason we dissected fruits from 16-28 days after pollination (torpedo stage to the onset of desiccation) at 16°C for germination at 22°C, a germination treatment that in general results in around 10-25% germination in our hands. We recorded the position of each seed and partitioned variance in germination between fruits, position of seed in fruit (base, near pedicel, to tip) and residual variation, i.e. that occurring randomly from seed to seed (Fig. 1A, B). At most timepoints the majority of variance was not explained by either fruit-to-fruit variation, or position in fruit, suggesting that dormancy levels varied randomly between seeds, and was also not explained by seed size (Fig. 1E). The exception was 24 Days After Pollination (DAP) where we found significant fruit to fruit variation: this may reflect the fast transitions in dormancy that take place at this developmental stage (Chen et al., 2025) rather than any lasting fruit to fruit variation, because after 25 DAP the fruit-specific effect could not be observed. Seed-to-seed variation rather than fruit to fruit was also previously found to explain germination variance in mature seeds (Abley et al., 2021). To further understand whether there was a spatial pattern in seed behaviour, we correlated the germination status of each seed to its neighbours (Fig. 1C, D). Interestingly, we repeatedly detected a significant correlation between the germination of an individual seed with that of the seeds in the -2 or +2 position in the locule, and at the latest developmental stage where the +/-2 effect is strongest, also at -4 and +4. Within each locule alternate seeds are connected to the opposite vascular strand of the silique (Fig. 1D), so our data supports the hypothesis that seeds with an adjacent connection to the maternal vascular system are more likely to share dormancy characteristics.

**Fig. 1.**
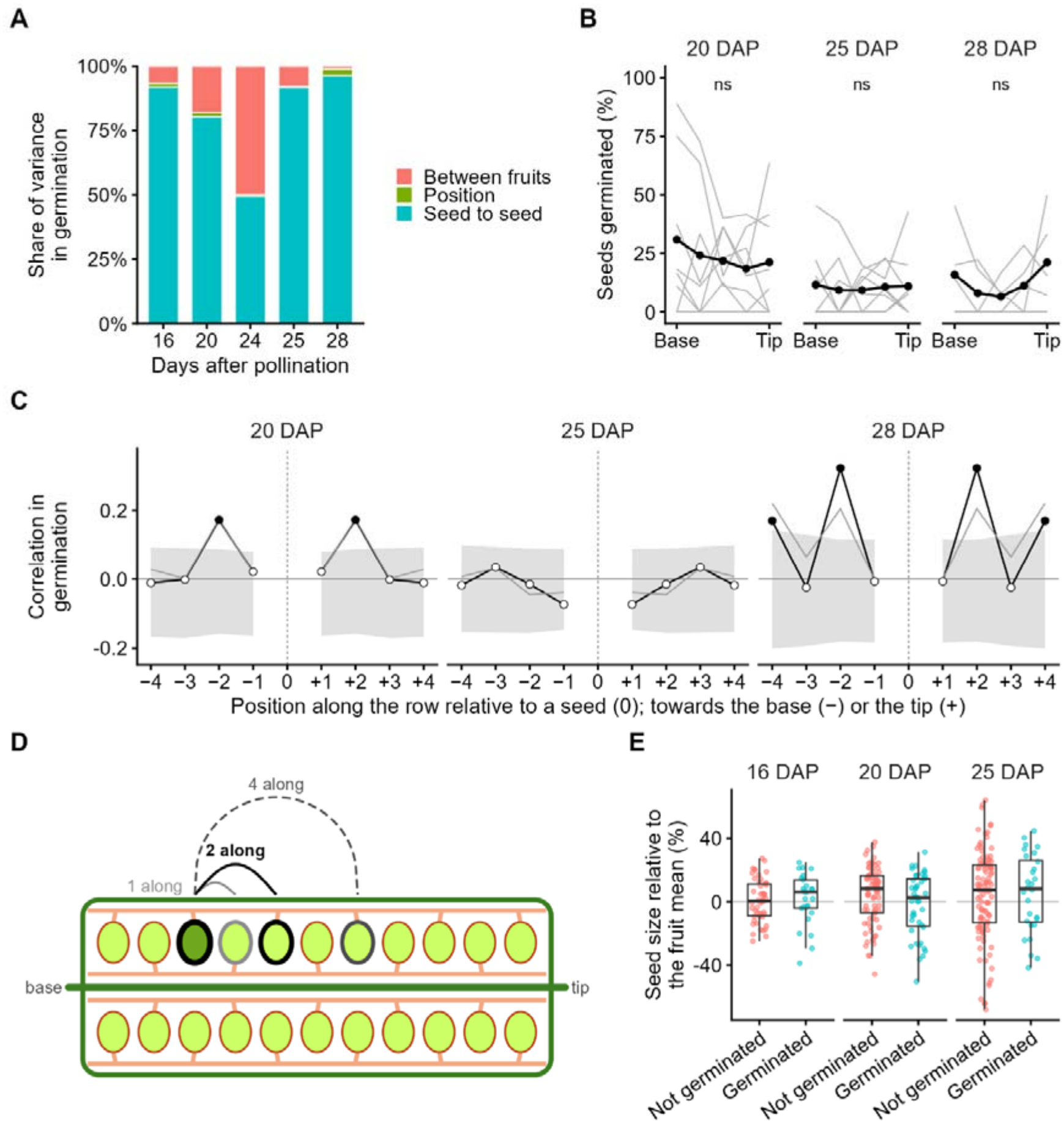
Germination varies among the seeds of a fruit, and adjacent seeds on the same placenta tend to share their outcome (*Arabidopsis thaliana*, mothers grown at 16 °C; 32 fruits, 1,672 seeds; 16–28 DAP). (A) Share of the variance in germination (germinated or not) between fruits, with base-to-tip position, and between seeds within a fruit (linear mixed model). (B) Seeds germinated in each fifth of the fruit, base to tip, at 20, 25 and 28 DAP; grey lines, individual fruits; black, mean of the fruits; ns, no significant effect of position (likelihood ratio test for position in a logistic mixed model with fruit as a random intercept, fitted per stage; Holm-adjusted for multiple comparisons across stages). (C) Correlation in germination between a seed (0) and the seeds one to four positions from it along the row, at 20, 25 and 28 DAP. Outcomes were centred on the mean of their row; black, Pearson correlation over all pairs of seeds that many positions apart; grey band, 95% range of the same correlation when outcomes are shuffled among the seeds of each row (2,000 draws); filled points, P < 0.05 (two-sided permutation test); grey line, same correlation but by distance, showing the same trend. (D) The fruit opened flat, showing both locules. Seeds alternate between the two placentae of a locule, so one along = other placenta, two and four along = same placenta. (E) Seed size relative to the fruit mean, not germinated and germinated, at 16, 20 and 25 DAP (12 fruits, 329 hand-outlined seeds).

Previously we showed that maternal ABA delivered via the fruit vascular system is sufficient to induce primary seed dormancy (Chen et al., 2025). Therefore we aimed to use ABACUS2 to test whether seed-to-seed variation in seed ABA content can explain variance in germination. Fluorescence imaging of mature seeds and then dormancy testing is impossible because removing the seed coat to image the seed tissues will necessarily cause dormancy loss. Therefore we imaged intact seeds during seed maturation and tested whether ABA content during seed set was lower in seeds which subsequently germinate when placed on water agar (Fig. 2A-D).

**Fig. 2.**
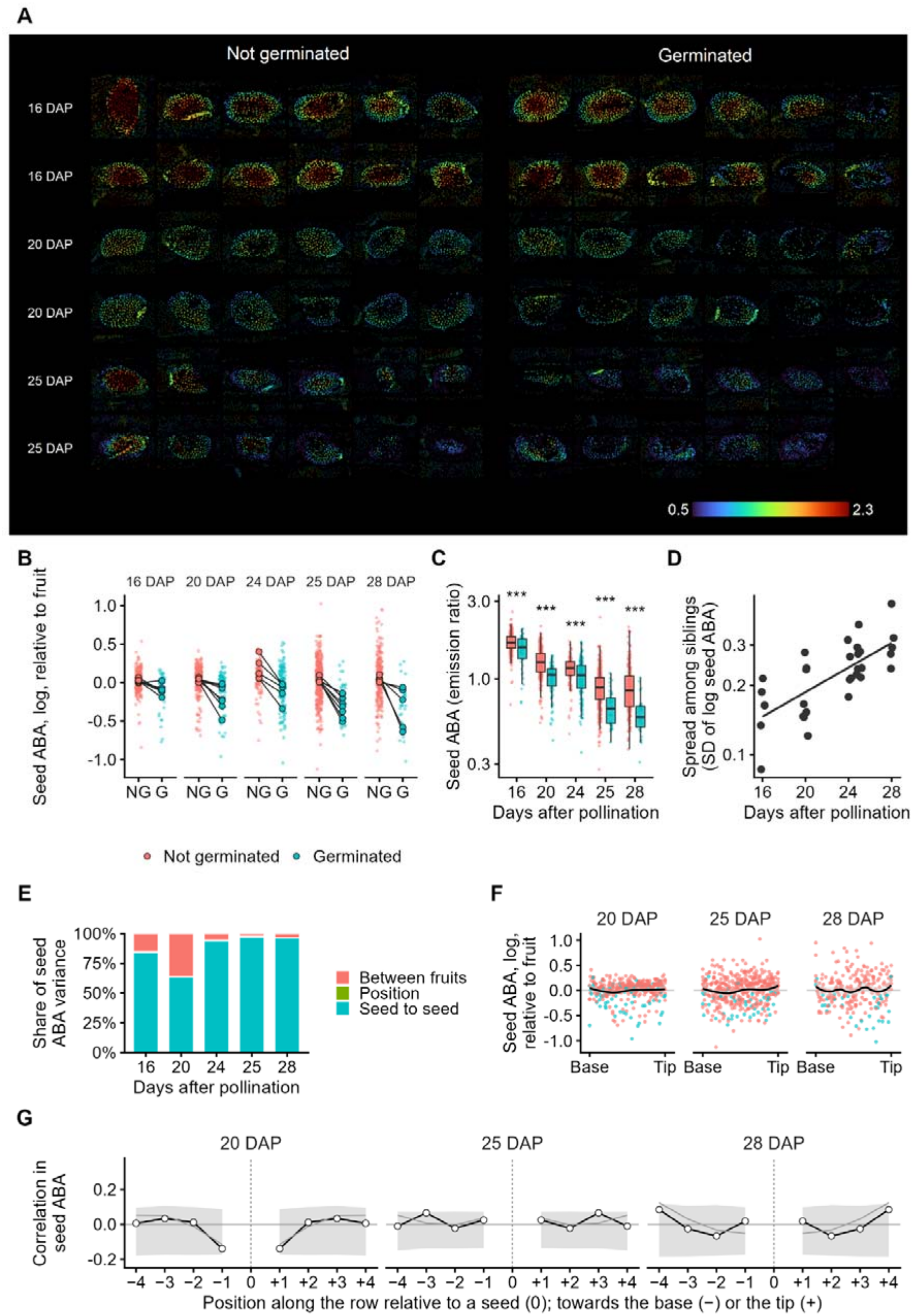
Within a fruit, the seeds with more ABA do not germinate, but seed ABA is not shared between neighbours. (*Arabidopsis thaliana*, ABACUS2, mothers grown at 16 °C; 32 fruits, 1,672 seeds). (A) Illustrative image showing seeds outlined in two fruits each at 16, 20 and 25 DAP (one fruit per row, labelled by stage), not germinated and germinated. Six seeds per class per fruit are shown, and these are evenly spaced through the ABA ranking within fruits, showing the full distribution within each class. The nuclei outside the seed itself are dimmed. (B) Seed ABA relative to the fruit mean; lines join fruit means, split by germination outcome (NG, not germinated; G, germinated). (C) Seed ABA of all scored seeds per stage, not germinated vs germinated (colours as in B); *** P < 0.001, linear mixed model of log seed ABA with fruit as a random intercept, fitted per stage. (D) Spread of seed ABA among the seeds of each fruit (standard deviation of log seed ABA) against age; one point per fruit; line, linear fit of log spread on age over all fruits. (E) Share of seed ABA variance between fruits, with base-to-tip position, and between seeds within a fruit (linear mixed model). (F) Seed ABA relative to the fruit mean against position, base to tip, 20–28 DAP; loess fit line, shows no strong overall trend from base to tip. (G) Correlation in seed ABA between a seed (0) and the seeds one to four positions from it along the row, at 20, 25 and 28 DAP; drawn and tested as in Fig. 1C, and on the same scale. No point is filled: no correlation with P < 0.05.

Within a fruit we found that germinating and non-germinating seeds differed on average in ABA content, with non-germinating seeds having a small but significant increase in seed ABA 16 DAP and the magnitude of this difference growing as seed maturation progressed (Fig. 2B, C) from about an 11% difference at 16 DAP to a 31% difference at 28DAP. This difference was robust both within individual fruits and when seeds were pooled across fruits of equivalent developmental stages, demonstrating that ABA content, as measured by the ABACUS2 emission ratio, is associated with germination even early in seed development. However, seed ABA levels were more homogenous between seeds early in development and the variance among seeds increased as seed maturation progresses, suggesting that primary seed dormancy is influenced by seed ABA levels throughout seed development and maturation with the spread among siblings within a fruit approximately doubling from 16 to 28 DAP (Fig. 2D). Again, we found that the majority of ABA variation was between individual seeds, rather than fruit to fruit, and was not related to the overall position of the seed in the fruit (Fig. 2E, F). However, we did not detect a relationship in ABA content between seeds and those 2 places or 4 places removed, as we did for dormancy (Fig. 2G). This may be because the sensor reading of seed ABA is noisy or because other maternal factors also affect dormancy outcomes.

We previously showed that although maternal ABA synthesis is necessary for dormancy induction at 16°C, this ABA is sensed in the zygote (Chen et al., 2025). Imaging through the seeds we could clearly reveal that temperature impacts ABACUS2 emission ratios in the embryo (Fig. 3A), suggesting it should be possible to detect the impact of maternal ABA deficiency on embryo ABA. Therefore we crossed ABACUS2 with the ABA-deficient mutant *aba2-1* in order to visualize the impact of maternal ABA deficiency on embryo ABA levels. During seed set we first compared seed ABA levels between Col-0 controls, nitrate-fed Col-0, which should result in lower seed ABA levels (Matakiadis et al., 2009), and *aba2-1*, all set at 16°C. Surprisingly, we found no significant difference in seed ABA at either 8, 16 or 24 DAP. This was also true of other silique tissues, including the vascular system and valves (Fig. 3B, C), although we do detect a strong reduction in ABA levels by LC-MS of whole developing fruits in *aba2-1* compared to WT (Fig. 3D). Nitrate-fed seeds did tend to read lower from 16 DAP, by 10–25%, a smaller fall than the halving measured by LC-MS in dry seed (Fig. 3B, C, G). The *aba2* mutants lack seed dormancy, even when set at low temperatures (Leon-Kloosterziel et al., 1996; Kendall et al., 2011), so we first hypothesised that *aba2-1* is an especially leaky allele, or that because *ABA2* encodes XANTHOXIN DEHYDROGENASE, perhaps the mutant accumulates xanthoxin intermediates that also interact with the sensor.

**Fig. 3.**
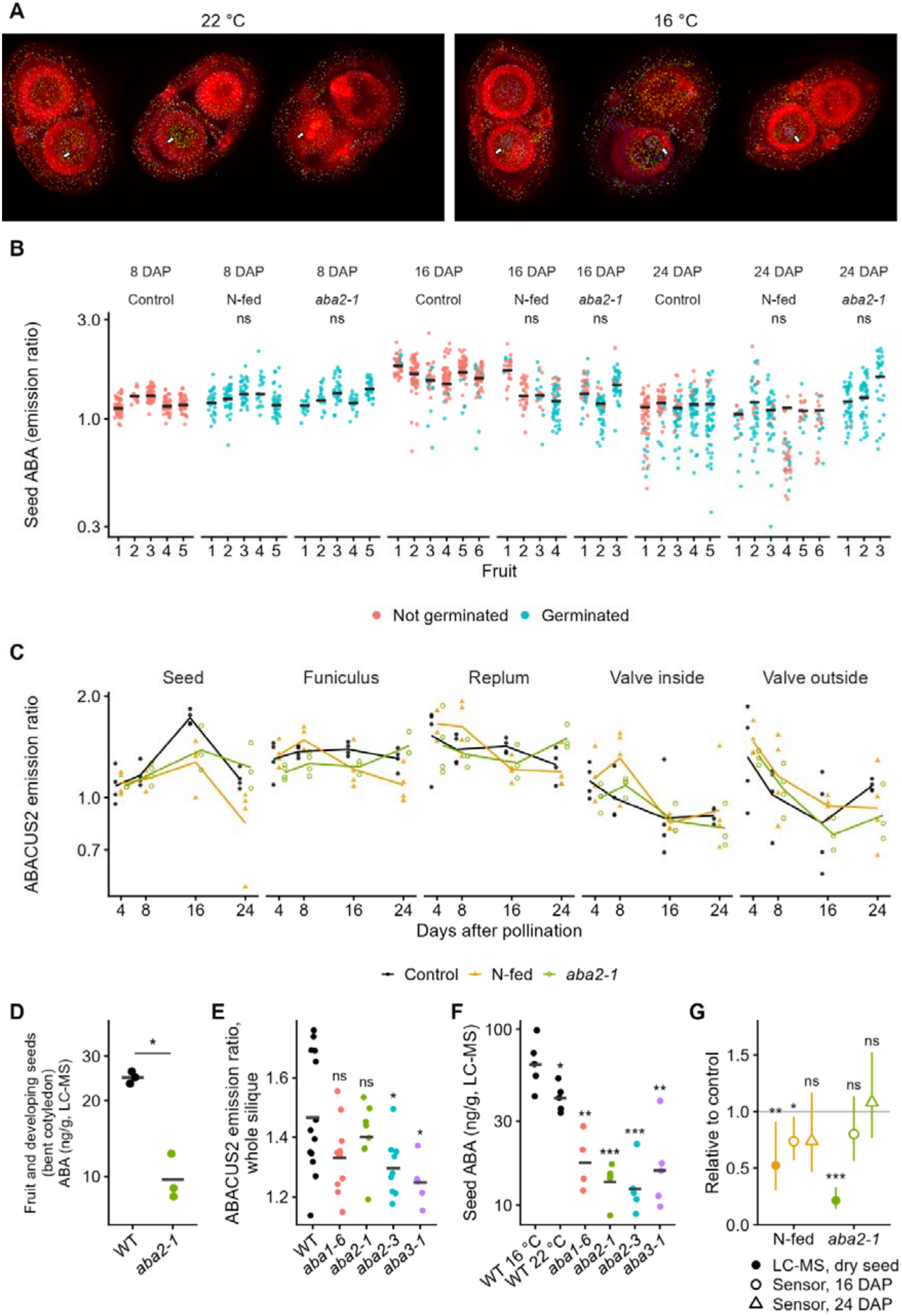
ABACUS2 reads differences in seed ABA as smaller than LC-MS does. (A) Cross sections through fruits from mothers at 22 °C (left) and 16 °C (right), cut through seeds and embryos at the bent-cotyledon stage: nuclei coloured by ABACUS2 emission ratio over a plasma-membrane marker; arrows, embryos. Illustrative images. (B) Seed ABA of every scored seed in whole fruits, control, maternal nitrate (N-fed) and *aba2-1* at 8, 16 and 24 DAP; colour, germination outcome; bars, fruit geometric means. Each age was imaged as one set. The label above each N-fed and *aba2-1* group compares it with the control of the same age, with the fruit as the replicate (Welch’s two-sample t-test on fruit means): ns, not significant. (C) Emission ratio per tissue over development, showing control, N-fed and *aba2-1*; separated by tissue types. Points, one image per fruit (three or four fruits per group); lines join geometric means. Shown as a description of the time course; the seed values at 16 and 24 DAP are compared with control in G. (D) ABA by LC-MS in fruits with developing seeds at the bent-cotyledon stage, WT and *aba2-1*, plants grown at 16 °C. Points, samples (n = 3); bars, geometric means; * P < 0.05 (Welch’s two-sample t-test). (E) Whole-silique emission ratio, of multiple ABACUS2 *aba* double mutants. One point per silique, bars show geometric means. Asterisks compare each line with all WT siliques (Welch’s two-sample t-test, Holm-adjusted for multiple comparisons): ns, not significant; * P < 0.05. (F) Seed ABA by LC-MS of mature dry seed. Data points show progeny from individual parents. Asterisks compare each group with WT 16 °C (Welch’s two-sample t-test, Holm-adjusted for multiple comparisons): * P < 0.05; ** P < 0.01; *** P < 0.001. (G) Seed ABA relative to control after maternal nitrate (N-fed) and in *aba2-1*: by LC-MS in dry seed (filled circles; *aba2-1*, the same data as in F; N-fed, dry seed from mothers at 16 °C fed 50 mM nitrate, 40.0 against 76.2 ng/g in the control, n = 5) and by ABACUS2 in the seeds of the hand-labelled images at 16 and 24 DAP (open symbols, the same data as in C). Points show the ratio to control with 95% CI; grey line, no change. Asterisks compare each treatment with its control (Welch’s two-sample t-test): ns, not significant; * P < 0.05; ** P < 0.01; *** P < 0.001.

We therefore crossed ABACUS2 to *aba1-6, aba2-3* and *aba3-1* and compared ABA levels in seeds by LC-MS or ABACUS2 imaging (Fig. 3E, F). Of these combinations, only in *aba2-3* and *aba3-1* did we detect significant differences in ABACUS2 emission ratio in whole siliques, although the absolute difference in emission ratios was small (about 10-15% lower). By LC-MS, dry seed of all four lines held 72–80% less ABA than wild type (Fig. 3F). The differences in emissions ratios fell within the range of the differences we observed between seeds that germinated under these conditions and seeds that did not (Fig. 2C) and thus we concluded that the biosensor reads large falls in ABA as small changes in emission ratio. The implications for the use of the biosensor are discussed below.

## Discussion

Arabidopsis and many species show coat-imposed physiological dormancy, and for this reason any assay that damages the seed coat means that future analysis of primary seed dormancy depth is impossible. Thus in the past it was possible to measure ABA in individual seeds (Kanno et al., 2010) but not in conjunction with a dormancy test. We also failed to image ABACUS2 through the intact seed coat, in part because of tissue depth and the high background autofluorescence of the seed coat. We overcame these hurdles by imaging ABACUS2 during seed maturation, sowing seeds immediately afterwards and scoring germination. This approach is reasonable because the effects of seed set temperature on seed dormancy can already be observed in torpedo stage and early green cotyledon stage seeds (Chen et al., 2025). We also found that ABACUS2 plants consistently produced seeds with less primary dormancy than Col-0 in the same environment, which led to increased frequency of germinating seeds when set at 16°C and enabled this study. This clearly showed that individual seed ABA levels correlate with the probability of germination, and therefore that variation in ABA loading by the mother could enable maternal bet-hedging strategies.

This finding clearly supports the general theory of Johnston and Bassel (2018) that changes to seed ABA levels can lead to bifurcation of signalling networks into germinating and non-germinating states. However, where Johnston and Bassel considered the influence of noise in signal transduction on ABA synthesis and decay during imbibition as a likely source of behavioural variation, our analysis suggests that this noise arises from variation in ABA accumulation during seed set. At low temperatures, ABA is loaded into seeds from the maternal vasculature (Chen et al., 2025) but it is also possible that zygotic ABA metabolism contributes to differences in ABA accumulation between seeds. However, the maternal ABA hypothesis has the advantage of explaining variation in fruit traits and pericarp ABA that frequently accompanies bet-hedging strategies. That the maternal vascular system influences dormancy variation is clearly supported by the observation that seeds with adjacent vascular connections to the fruit are more likely to share dormancy status (Fig. 1C). We could not show however that adjacent seeds had similar ABA levels: this may be because ABA measurements are noisy and the sample size was too small, that the limit of detection of ABACUS2 does not allow it to detect smaller ABA changes that mediate the positional effect, or it may point to ABA-independent influences of the vascular system that too can impact primary seed dormancy. Ovule initiation has also been shown to occur in an alternating pattern leading to correlations in the size of ovules separated at 2-positions and 4-positions apart during development (Yu et al., 2020) and this may also contribute to a pre-patterning of this relationship.

Differences in ABA content between seeds could arise due to noise within maternal ABA transport and/ or via variation in ABA metabolism in individual seeds. Our attempts to isolate the maternal contribution to variation in seed ABA were limited by unexpected behaviour of the ABACUS2 biosensor in an ABA-deficient background, where we could not clearly distinguish differences in ABA levels between mutant and WT. ABACUS2 emission ratios clearly change in response to applied ABA (Rowe et al., 2023; Anfang et al., 2026) and to induction of ABA biosynthetic or catabolic gene expression (Rowe et al., 2023) and has been successfully used to analyse ABA transport (Zhang et al., 2025) and movement in response to environmental variation (Chen et al., 2025; Anfang et al., 2026). The reason for the maintenance of ABA signal in biosynthetic mutants remains unclear. We rule out hyperaccumulation of intermediates in ABA synthesis in *aba2* and *aba3* mutants because signal persisted in *aba1-6* (Fig. 3E). It is known that all previously characterised ABA-deficient mutants retain some background ABA synthesis (Leon-Kloosterziel et al., 1996), either because of leakiness or the existence of alternative but unknown modes of ABA synthesis. However, LC-MS nevertheless reveals strong reductions in seed ABA content in all the mutants tested, in developing fruits or in dry seeds (Fig. 3D, F). We conclude either that at some concentrations biosensor dynamic range is low or that background activity results in a high limit of detection between mutant and WT levels. Nevertheless ABACUS2 is clearly useful for many applications. We find that within an image, the sensor ranks seeds reliably (WT, nitrate-fed and *aba2-1*); but for levels between genotypes it is necessary to combine this with an alternative measurement tool such as LC-MS, to be sure that observed differences are biologically meaningful. Because ABACUS2 measures ABA in the nucleus, variation in the subcellular location of ABA cannot be ruled out as a confounding factor.

## Materials and Methods

### Plant material and growth conditions

All lines are in the Col-0 background. The ABA biosensor line ABACUS2-400n (Rowe et al., 2023) was crossed with the ABA-deficient mutants *aba1-6, aba2-1, aba2-3* and *aba3-1* obtained from the Nottingham *Arabidopsis* Stock Centre. All plants used were homozygous for the mutation, exhibited visible ABA-deficiency phenotypes, and were pre-screened for strong biosensor expression. Unless stated otherwise, wild type (WT) and control refer to pUBQ10:ABACUS2-400n-nls in Col-0. Plants were grown in long days (16 h light at 22 °C, 8 h dark at 20 °C) until bolting and then either kept at 22 °C or moved to 16 °C in the light and 14 °C in the dark as described previously (Chen et al., 2025). For maternal nitrate feeding (N-fed), plants at 16 °C were watered with 50 mM ammonium nitrate solution instead of water once at the start of bolting. Flowers were marked on the day of pollination, and fruit age is given in days after pollination (DAP).

### Imaging of whole fruits

Fruits were imaged as described (Chen et al., 2025) on a Zeiss AxioZoom.V16 with a 1x objective. CFP was excited with the blue LED (423–452 nm) of a Lumencor SPECTRA 3 light engine through a 438/29 filter at 30% intensity. Emission was collected for CFP with the Zeiss 47 HE CFP filter cube, and for YFP with a second 47 HE cube fitted with a 544/24 nm bandpass filter. Plants were screened at first flowering, and only those with nuclear signal readily detected by epifluorescence were used. The upper part of both valves was removed with a fine needle, the fruit was mounted in perfluorodecalin, and imaging began within 5 minutes of taking the fruit from the plant. Each fruit was imaged as a row of overlapping tiles.

All ABA-deficient ABACUS2 lines were also imaged on a Leica SP8 confocal microscope with an identical imaging strategy to that used by Rowe *et al*., (2023) and this gave the same result as the epifluorescence microscope.

### Germination of the imaged seeds

Straight after imaging, every seed was taken from the fruit and sown on 0.9% water agar at 22 °C, keeping the order of the seeds in each locule so that each seed on the plate could be matched to its position in the image. Germination was scored as radicle emergence 7 days after sowing. Seeds are described by what was scored, as germinated or not germinated. In total 32 control fruits and 1,672 seeds were imaged and scored.

### Image analysis

Nuclei were segmented and their emission ratios measured in Fiji (Schindelin et al., 2012) with the FRETENATOR2 plugin (Rowe et al., 2023), using the Segment and Ratio function on the CFP channel and excluding objects below 50 or above 1,000 pixels. The tiles of each fruit were stitched, and seed outlines segmented. Seed ABA is the emission ratio of the seed, calculated as the summed FRET-channel intensity over the summed donor-channel intensity of its nuclei; although in all cases taking the median of the nuclei gave the same conclusions. In whole-fruit images most of the nuclei read in a seed belong to the seed coat. Seed positions without sensor signal were not scored. Position along the fruit runs from the base (pedicel) to the tip. Each imaged row of seeds is one locule, in which seeds alternate between the two placentae, so seeds two positions apart share a placenta. Seed size (Fig. 1E) is the projected area inside a hand-drawn outline of the seed.

### Cross sections

Fruits at the bent-cotyledon stage from plants at 22 °C and 16 °C, carrying ABACUS2 and a plasma-membrane RFP marker (PM-rb; Nelson et al., 2007), were embedded in low melting point agarose and immediately sectioned on a Leica Vibratome with 100 µm sections before imaging using the same epifluorescence microscope as above.

### ABA measurement by LC-MS

ABA was measured as described (Chen et al., 2025). Tissue was ground and extracted overnight at 4 °C in isopropanol : acetic acid (99 : 1) with d6-ABA (OlChemIm) as the internal standard. After centrifugation the supernatant was dried, resuspended in methanol, passed through a 0.22 µm filter and analysed by UPLC-MS on a Waters Xevo TQ Absolute. Dry seed was freshly harvested mature seed, each sample the progeny of one plant. Fruits with developing seeds (Fig. 3D) were whole fruits at the bent-cotyledon stage from WT and *aba2-1* plants at 16 °C, three samples per genotype. ABA is given in ng per g of tissue.

### Statistical analysis

Analyses were done in R 4.3.2 with the packages lme4 and lmerTest. The fruit is the replicate for the imaged seeds. The share of variance (Figs 1A, 2E) comes from a linear mixed model fitted at each stage, of the germination outcome (0 or 1) or of log seed ABA, with position along the fruit as a fixed effect and fruit as a random intercept. The effect of position on germination (Fig. 1B) was tested at each stage by a likelihood ratio test of the same position term in a logistic mixed model with fruit as a random intercept, Holm-adjusted across stages. Seeds that germinated and seeds that did not (Fig. 2C) were compared at each stage with a linear mixed model of log seed ABA with fruit as a random intercept. The spread of seed ABA within a fruit (Fig. 2D) is the standard deviation of log-transformed seed ABA, one value per fruit, with a linear regression of log-spread against age.

For the correlation between neighbours (Figs 1C, 2G), germination outcomes or log-transformed seed ABA were centred on the mean of their row, and the Pearson correlation was taken over all pairs of seeds a given number of positions apart. The null distribution came from shuffling the values among the seeds of each row 2,000 times, giving a two-sided permutation P value.

Treatments and genotypes (Fig. 3) were compared with Welch’s two-sample t-tests on log values, with the fruit, silique or sample as the replicate, with Holm adjustment for multiple comparisons.

## Abbreviations

ABA: abscisic acid
DAP: Days After Pollination
ABACUS2: abscisic acid concentration and uptake sensor 2
LC-MS: liquid chromatography mass spectrometry

## Acknowledgements

We thank James Rowe (University of Sheffield) and Alexander Jones (Sainsbury Laboratory, University of Cambridge) for initial help with biosensor imaging optimization and for making the lines and analysis software freely available. The plasma membrane marker line was supplied by Enrico Coen’s Lab (John Innes Centre) and ABA-deficient lines were supplied by the Nottingham Arabidopsis Stock Centre. We also thank the John Innes Centre metabolomics and bioimaging platforms.

